# Integration of visual and haptic compliance cues during grasp

**DOI:** 10.64898/2026.12.17.774764

**Authors:** Jenna Fradin, Clément Alberge, Elodie Bouzbib, André Mouraux, David Gueorguiev

## Abstract

Compliance perception plays an important role in both object identification and object manipulation. We learn through daily experiences to associate the felt softness of an object with the visual deformations that occur when we interact with it. Although visual and haptic cues are generally combined according to their respective reliability, it remains unclear how the reliability of haptic cues is processed and how the weights of these cues are adjusted when discrepancies are noticed. To better understand the integration of visual and haptic cues involved in compliance perception, we designed a grasping task that introduced a sensory conflict using a virtual environment. We manipulated the deformation of a virtual object that was superimposed on its physical counterpart, creating mismatches between what participants saw and touched. We further explored how hand dominance influences the reliance on visual or haptic information, and whether it impacts how the object is explored. The results show that visual manipulations can influence compliance perception in virtual environments, in line with previous studies. Although no difference in the effect of visual manipulation was observed between dominant and non-dominant hands, the results showed an influence of the handedness score. Mixed-handed participants were more sensitive to the visual cues. Since no clear differences in exploratory behavior were observed between strongly lateralized and mixed-handed participants, this effect may originate from differences in the processing of visual and haptic information that impact the weight on the visual cues depending on the degree of hand lateralization. These findings raise questions about whether the underlying mechanisms stem from reliability perception or long-standing biases in cue weighting.

## Introduction

The material properties of everyday objects vary considerably and recognizing and processing these properties are essential to correctly identify and manipulate them (1, 2). A major haptic property encountered in daily interactions is compliance. In materials engineering, compliance is defined as the ratio between the deformation of the material and the applied force. In touch, compliance perception is encoded through the combined processing of cutaneous, kinesthetic, and proprioceptive cues (3–6). Therefore, perceiving an object’s compliance requires processing both position and force cues, which are primarily kinesthetic and proprioceptive, but can also be inferred through the visual deformation of the surface as well as finger displacement (7, 8), making compliance perception multisensory.

Although visual dominance is often observed in visuo-tactile tasks, the sensory system integrates sensory cues according to the maximum-likelihood estimation (MLE) model, weighting each sensory input in proportion to its relative reliability (9). For example, when visual cues are degraded, the sensory weights are rebalanced in favor of touch. Sensory thresholds for position cues are generally lower in vision (10) while the sense of touch is particularly sensitive to force (11). Despite the contribution of both position and force information to compliance perception, it remains unclear how the reliability of these distinct haptic cues is assessed, and how they are combined with vision to mediate human perception of compliance.

Compliance is typically estimated through active haptic exploration of the object, which can be done using either the dominant or the non-dominant hand. Previous studies have reported perceptual differences between the two hands when estimating the weight and size of an object (12, 13). In the rubber hand illusion (14), the proprioceptive drift towards the rubber hand is smaller for the dominant hand, which was attributed to its greater dexterity or more intensive daily use (15). This is in line with the MLE hypothesis. If sensory estimates from the dominant hand are more reliable, they should be less affected by conflicting visual information. These findings raise the question of whether haptic compliance estimates are less precise when the object is explored with the non-dominant hand, which would reduce the weight given to haptic cues and increase reliance on visual cues.

Beyond hand dominance, hand preference is not strictly categorical and varies along a spectrum, ranging from strongly left-handed or right-handed to mixed-handed (16). When the rubber hand illusion (14) was induced on the left hand, mixed-handed participants experienced a stronger illusion compared to strongly right-handed participants (17). The authors interpreted this effect as reflecting greater interhemispheric interaction in mixed-handed individuals, although evidence for increased interhemispheric connectivity in this population remains debated (18). Regardless of the underlying mechanism, this suggests that the degree of lateralization, and not only the hand used, could modulate how visual and somatosensory information are combined, potentially influencing visuo-haptic integration in compliance perception.

In virtual environments, the visual properties of an object can be modified without altering its physical properties, making it possible to introduce mismatches between what participants see and feel with their sense of touch. Previous studies on compliance perception in virtual reality (VR) have shown that manipulating visual deformation can modify perceived compliance (19). Bouzbib et al. (20) demonstrated that altering only visual deformation was sufficient to induce a feeling of compliance when touching a fully rigid tangible object. Similarly, Weiss et al. (21) showed that altering visual deformation and manipulating the movement of the virtual fingers during object compression can create the sensation of interacting with a softer or harder object. Using this technique, we designed a grasping task to investigate how visual and haptic cues are integrated during compliance perception when VR is used to introduce a controlled sensory conflict. By asking participants to compress deformable objects whose visual deformation was manipulated with either their dominant or non-dominant hand, we explored whether reliance on visual and haptic cues was influenced by the hand used for exploration. Our hypothesis was that participants would show greater reliance on visual cues when using their non-dominant hand, as the non-dominant hand is generally less proficient in fine haptic discrimination tasks. As hand preference varies along a continuum, and since the degree of lateralization may modulate sensitivity to visuo-somatosensory illusions (17), we also explored whether the degree of lateralization, assessed with the Edinburgh Handedness Inventory, modulated reliance on visual cues. Finally, we explored whether visual manipulation influenced exploratory behavior when participants grasped the objects by computing the normal contact forces measured during object manipulation. We hypothesized that the number of grasps and the applied force could reflect how participants weighted the haptic cues with respect to the visual deformation.

## Material and Methods

### Ethical Approval

The study was approved by the research ethics committee of Sorbonne Université (CER-2024-FRADIN-Deviant-00316) and was conducted in accordance with the Declaration of Helsinki guidelines. Participants received detailed information regarding the experimental task and provided their informed consent before participating.

### Stimuli

Two deformable objects were designed for manipulation. Each object consisted of a silicone rectangular cuboid (*H × W × L* = 80 × 50 × 30 mm) with different physical stiffness: 8 N/cm for the reference and 7.5 N/cm for the comparison. The two stiffness levels were chosen based on a preliminary experiment, which was performed only in the tactile modality, showing that most participants correctly identified the more compliant object in 80 to 90% of trials, making the task feasible but challenging enough to expect a significant effect of the visual illusion. To achieve different stiffness levels, the mixing ratio of the two-part silicone elastomer (Ecoflex^*TM*^ 00-30), used to mold the objects, was adjusted with a ratio of 1:1 for the reference object and 2:1 for the comparison object. Before data collection for a given participant, the objects were coated with talcum powder to reduce differences in adhesion associated with different elasticities (softer samples are often more adhesive). A pre-calibrated capacitive force sensor (SingleTact, PPS US, Glasgow, UK) was integrated into each object on one of the two sides in contact with the fingers and connected to an Arduino Uno board. Force measurements were acquired during object manipulation through the Arduino (50 Hz sampling rate) and transmitted to the computer.

### Experimental Setup

Participants were seated in front of a table and wore a VR headset (Meta Quest 2). The virtual environment was designed in Unity3D and reproduced the physical scene. It consisted of a table on which the deformable objects were placed. The virtual objects were collocated with their physical counterparts and had the same dimensions. Participants’ hands were substituted by avatar hands that followed the user’s real hands but were subject to FinalIK’s Cyclic Coordinate Descent Inverse Kinematics algorithm (http://root-motion.com) when the objects were compressed. The algorithm adjusted the kinematics of the virtual fingers, so that they remained in contact with the surface of the virtual object while compressed.

The visual deformation of each object was determined by the force applied to the tangible object and its stiffness constant, based on Hooke’s law: 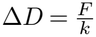, with *D* the deformation (in cm), *F* the applied force (in N) and *k* the visual stiffness (in N/cm).

### Preliminary Study

A preliminary study was conducted to determine the range of visuo-haptic consistency, namely the range for which visual deformation of the objects was perceived as being possibly consistent with their physical deformation. Six right-handed participants (2 female, 4 male, mean age 27.5) took part in this study. They had normal or corrected-to-normal vision and little or no prior experience with virtual reality.

#### Experimental Design and Procedure

One object at a time was positioned on the table. A staircase procedure (22) was used to estimate the lower and upper bounds of the visuo-haptic consistency range. Participants compressed the tangible object and adjusted the stiffness range of the virtual object for which they perceived its visual deformation to be consistent with the physical deformation of the real object. Visual stiffness was adjusted using two virtual buttons, with the left one decreasing the visual stiffness and the right one increasing it. Visual stiffness levels ranged from 1 N/cm (soft) to 30 N/cm (stiff). To avoid order bias, the staircase started either from the lower bound (ascending condition) or from the upper bound (descending condition). Decreasing stiffness increments of 2, 1 and 0.5 N/cm were used to progressively refine the estimated range. The consistency range was displayed as a slider (Figure 1). For each object, participants tested the three increments in decreasing order in both ascending and descending conditions (3 increments × 2 orders = 6 reversals). The two objects were presented sequentially and the order of presentation was randomized across participants.

**Fig. 1.**
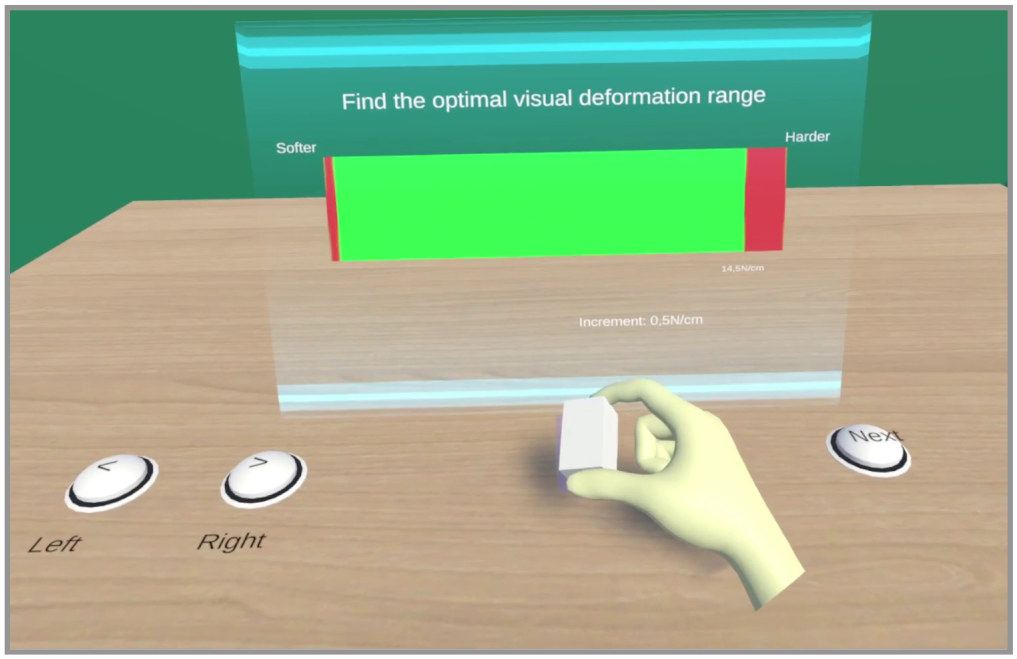
Preliminary Study. Participants compressed the tangible object and adjusted the stiffness of the virtual object using the virtual buttons: left to decrease stiffness and right to increase stiffness. The consistency range was visually represented by a slider (green: consistent, red: inconsistent).

#### Results of the Preliminary Study

The estimates obtained after the final and smallest increment (0.5 N/cm) were kept for the analysis. For each object, the median of the lower and upper thresholds across participants was used to define the visuo-haptic consistency range. The distribution of the lower and upper thresholds is shown in Figure 2. For the softer comparison object, the estimated median lower and upper thresholds were respectively 6.5 N/cm and 10 N/cm. For the stiffer reference object, the estimated median lower and upper thresholds were respectively 10.6 N/cm and 11.3 N/cm. The midpoint between the lower and higher boundaries’ median values was then selected as the virtual stiffness of each object for the main experiment. Based on these results, we chose to implement a visual stiffness of 8 N/cm for the comparison object and 11 N/cm for the reference object (Figure 2).

**Fig. 2.**
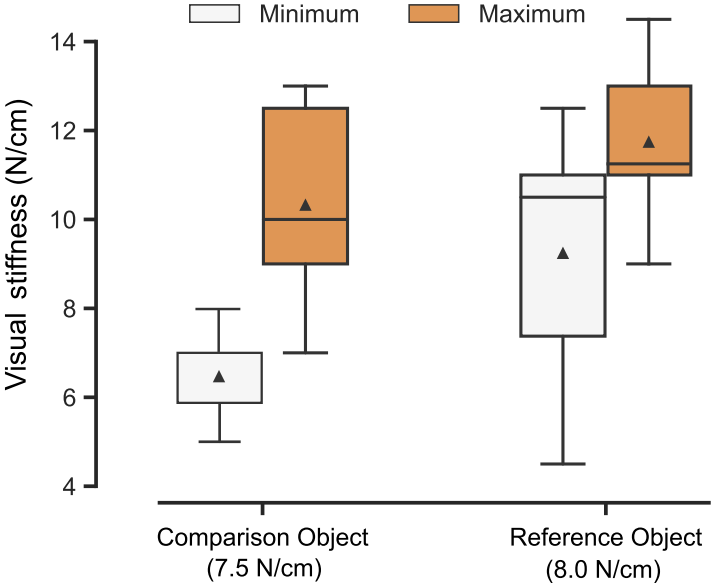
Estimated thresholds per object. Only the estimates from the last and smallest increment were kept. Boxplots represent the median, first and third quartiles, and the triangle indicates the mean. Haptic stiffness of each object is indicated in parentheses.

### Study of Visual and Haptic Compliance Integration

#### Participants

In the main experiment, a total of 16 right-handed participants (8 female, 8 male, 23.4 mean age) were tested. They had normal or corrected-to-normal vision and little or no prior experience with virtual reality. Before the test, all participants completed the Edinburgh Handedness Inventory (16). Participants were compensated 15 euros for their participation. The experiment lasted approximately 80 minutes, with a break halfway through.

#### Experimental Procedure

A two-alternative forced-choice task was used. The two objects were positioned on the physical table and participants were instructed to select the one they perceived as the more compliant. Participants were asked to sequentially compress each object between their thumb and index finger using either their dominant hand or non-dominant hand. Instructions on which hand to use were displayed on a virtual screen, and only the corresponding avatar hand turned yellow during the task to avoid confusion.

#### Virtual Environment and Experimental Conditions

A virtual environment similar to that used in the pilot study was used. It consisted of a table on which two virtual objects were positioned. Participants used the virtual buttons positioned next to each object to record their answers (Figure 3).

**Fig. 3.**
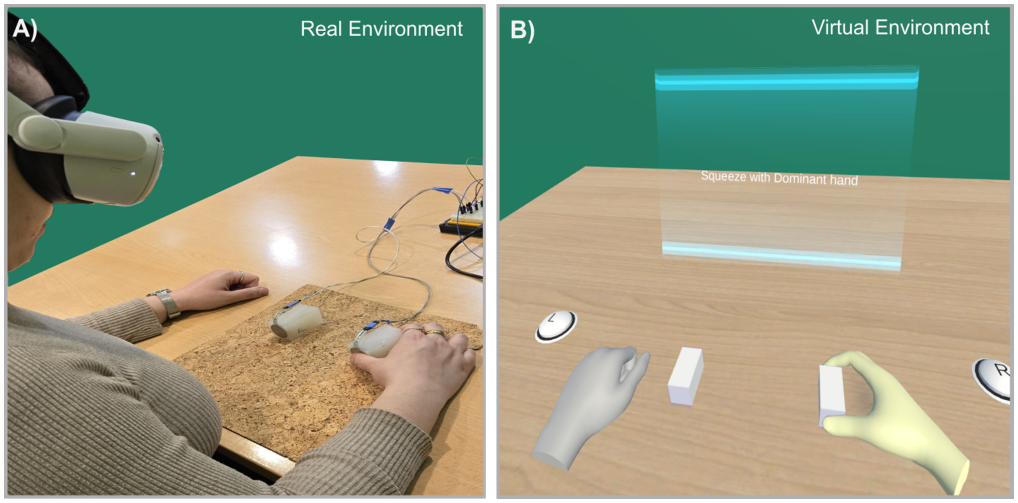
Experimental setup. (A) Real Environment. The participant is interacting with the tangible objects. One of the authors (JF) illustrates the task in the figure.(B) Virtual Environment. Avatar’s hand is compressing the virtual object. Virtual and physical objects are collocated.

The visual stiffness of the reference object was kept at 11 N/cm, the median value of the range of visuo-haptic consistency, while the visual stiffness of the comparison object was varied to manipulate its visual deformation. The visual stiffness of the comparison object was defined as *K*_*c*_ = *K* +Δ*K*, with *K* the visual stiffness determined from the preliminary study (8 N/cm) and Δ*K* ∈ {0, +3, +6}. Based on the consistency range obtained in the preliminary study, three conditions were created:

- For Δ*K* = 0, the visual stiffness of the comparison object was within its visuo-haptic consistency range. It represents the **congruent** condition.
- For Δ*K* = +3, the visual stiffness of the comparison object was increased beyond its visuo-haptic consistency range. The comparison and reference objects had the same visual stiffness.
- For Δ*K* = +6, the visual stiffness of the comparison object was additionally increased, making it visually stiffer than the reference object.

Each trial condition was presented 10 times for each hand, resulting in a total of 60 trials per participant (2 hands x 3 visual conditions x 10 repetitions). A training phase was conducted before the main experiment to familiarize participants with the task. It consisted of 6 trials, covering all combinations of the three visual conditions and the two hands (dominant and non-dominant) presented in randomized order.

### Data Analysis

#### Perceptual Response Analysis

The influence of the variables on perceptual results was analyzed using a Generalized Linear Mixed Model (GLMM). The GLMM was fitted to individual trial responses indicating whether the comparison object, which was always physically more compliant, was judged as more compliant than the reference object, with Visual Condition, Laterality Score and Interacting Hand as fixed effects, and a random intercept per participant. Visual Condition and Interacting Hand were treated as categorical variables, with Δ*K* = 0 and the dominant hand as reference levels, respectively. Laterality Score was included as a continuous variable. The model was fitted by maximum likelihood (Laplace approximation) with a logit link and binomial error distribution implemented in the lme4 package in RStudio. The model included the main effects and the interactions between Visual Condition and Interacting Hand, and between Visual Condition and Laterality Score.

The effects of visual condition and interacting hand on perceptual performance were further examined using non-parametric tests, as D’Agostino and Pearson tests showed that the proportions of correct responses were not normally distributed. Differences across visual conditions were analyzed using Friedman tests, followed by six pairwise Wilcoxon signed-rank tests with Holm correction (3 comparisons × 2 hands). Differences between the two hands were analyzed using Wilcoxon signed-rank tests with Holm correction for each visual condition. To further examine the influence of handedness on perceptual performance, Spearman correlations were used to assess the relationship between laterality score and proportion of reports of the comparison object being more compliant in the two conditions in which the visual stiffness was increased, separately for the two hands. The four correlations were adjusted for multiple comparisons using the Benjamini–Hochberg method.

Hand lateralization was also examined as a categorical variable. Participants were divided into two groups according to their laterality scores: mixed-handed participants (score ≤ 40) and strongly lateralized participants (score *>* 40). This cut-off is consistent with previous classifications of Edinburgh Handedness Inventory scores, in which values between −40 and +40 are considered to reflect mixed or slight hand preference, whereas scores above +40 indicate strong right-handedness (23, 24). Differences in perceptual performance between the two groups were analyzed using Mann–Whitney U tests for each of the two incongruent visual conditions, with data pooled across both hands. Holm correction was applied across the two comparisons. All statistical tests were conducted with a significance level set at *α* = 0.05.

#### Force Signals Analysis

The normal force applied to each object was recorded during manipulation using the embedded force sensor. Figure 4 shows an example of the force signals recorded for the two objects during a single trial. Participants were free to compress the stimuli and switch between the two stimuli as often as they wished during the trials. Force signals were smoothed using a Savitzky-Golay filter (third-order polynomial, window length 15 samples), which preserves the characteristics of the force peaks, such as peak amplitudes and widths. We computed the number of grasps and peak force indentation:

**Fig. 4.**
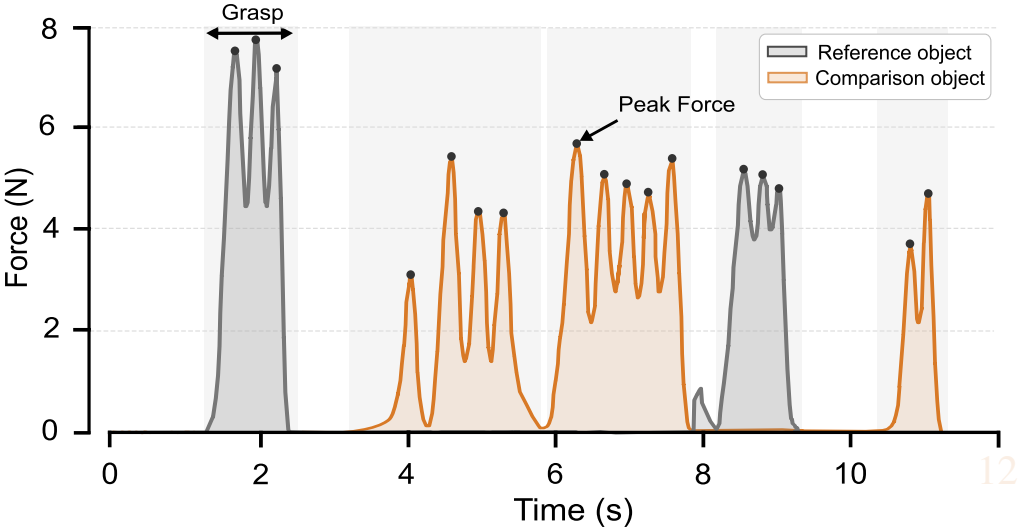
Example of force signal recorded during a single trial. Normal forces applied to the reference object (grey) and comparison object (orange) are shown as a function of the duration of the trial. The interval indicates one grasp, defined as the continuous period during which one object is manipulated. Within each grasp, peak indentation forces were extracted.

- A grasp was defined as the continuous period during which the participants held and manipulated an object. The number of grasps was counted separately for each object from the smoothed force signal. For each object, the baseline force was estimated as the 10^*th*^ percentile of the smoothed signal, and a grasp was considered to start when the force exceeded 0.5 times the standard deviation for the first 100 ms of the pre-grasp force signal. Interruptions of up to 1 s below this threshold were tolerated within a grasp. Contacts shorter than 500 ms were discarded to keep only full grasps, as defined in (25). Exploration time was calculated for each trial as the sum of the duration of all detected grasps for both objects.
- Peak forces were identified within each grasp from the first derivative of the smoothed force signal. Peak force indentations were detected when the derivative of the force over time changed from positive to negative during a grasp. The time interval between two peaks was restricted to be at least 100 ms in order to exclude finger shaking.

## Results

### Perceptual Response

The GLMM was fitted to 960 observations from 16 participants, with a random intercept for participant (variance = 2.16, *SD* = 1.47). Laterality score was mean-centered, and the dominant hand served as the reference level, so condition effects are estimated for the dominant hand at average laterality. Relative to the congruent condition, participants were less likely to choose the physically more compliant comparison object in both incongruent conditions, indicating that visual deformation biased their compliance judgments. This effect was significant in the Δ*K* = +3 condition (*β* = −1.52, *SE* = 0.36, *z* = −4.24, *p <* .001, *OR* = 0.22, 95% CI [0.11, 0.44]) and more pronounced in the Δ*K* = +6 condition (*β* = −1.98, *SE* = 0.35, *z* = −5.60, *p <* .001, *OR* = 0.14, 95% CI [0.07, 0.28]).

Laterality score was a significant positive predictor: participants with higher laterality scores were more likely to judge the physically more compliant comparison object as more compliant (*β* = 0.033, *SE* = 0.015, *z* = 2.19, *p* = .029, *OR* = 1.03 per unit, 95% CI [1.003, 1.064]). Hand had no significant effect on responses (non-dominant vs. dominant: *β* = −0.26, *SE* = 0.36, *z* = −0.72, *p* = .471, *OR* = 0.77, 95% CI [0.38, 1.56]). Neither laterality score nor hand showed a significant interaction with visual condition (laterality: Δ*K* = +3, *β* = 0.006, *SE* = 0.009, *z* = 0.71, *p* = .479; Δ*K* = +6, *β* = 0.002, *SE* = 0.009, *z* = 0.28, *p* = .777; hand: Δ*K* = +3, *β* = 0.64, *SE* = 0.47, *z* = 1.35, *p* = .177; Δ*K* = +6, *β* = 0.30, *SE* = 0.46, *z* = 0.65, *p* = .514).

Non-parametric statistical tests confirmed that participants’ perceptual judgments were significantly influenced by the visual conditions for manipulation with both the dominant hand (Friedman test: *χ*^2^ = 17.33, *p <* 0.001) and the non-dominant hand (Friedman test: *χ*^2^= 12.04, *p* = 0.002). For manipulation with the dominant hand, significant differences were found between the condition Δ*K* = 0 and Δ*K* = +3 (Wilcoxon test with Holm correction: *W* = 2.5, *p* = 0.005) and between Δ*K* = 0 and Δ*K* = +6 (*W* = 0, *p* = 0.004), while no significant difference was observed between the two incongruent conditions, namely for Δ*K* = +3 and Δ*K* = +6 (*W* = 26.5, *p* = 0.181). For manipulation with the non-dominant hand, post-hoc tests showed significant differences between the three conditions (Δ*K* = 0 vs Δ*K* = +3: *W* = 6.0, *p* = 0.019; Δ*K* = 0 vs Δ*K* = +6: *W* = 6.0, *p* = 0.01; Δ*K* = +3 vs Δ*K* = +6: *W* = 4.5, *p* = 0.019) (Figure 5.A). However, when performance was directly compared between manipulation with the dominant and non-dominant hands within each visual condition, no significant difference was found (Δ*K* = 0: *W* = 21, *p* = 0.983; Δ*K* = +3: *W* = 23, *p* = 0.621; Δ*K* = +6: *W* = 16, *p* = 0.983).

**Fig. 5.**
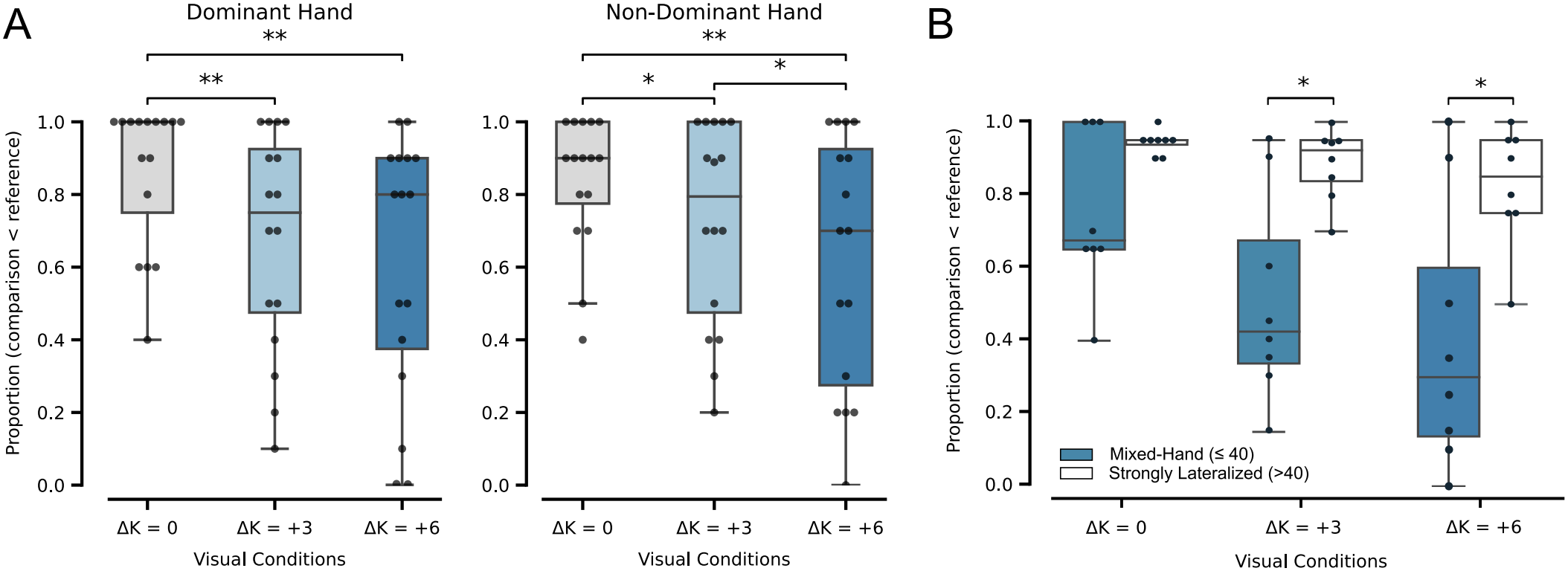
Influence of visual manipulation. (A) The proportion of trials in which the comparison object is perceived as more compliant than the reference is represented as a function of the visual conditions and for each hand separately. (B) The proportion of trials in which the comparison object is perceived as more compliant than the reference is represented as a function of laterality groups. Boxplots represent median, first and third quartiles. Error bars represent minimum and maximum values. Asterisks indicate significant pairwise differences (^*^*p* < 0.05, ^**^*p* < 0.01, ^***^*p* < 0.001.)

Pairwise comparisons showed that strongly lateralized participants were more likely to select the physically more compliant object than mixed-handed participants in the two incongruent conditions, Δ*K* = +3 (Mann–Whitney U test with Holm correction: U = 9, *p* = 0.034) and Δ*K* = +6 (U = 12.5, *p* = 0.045) (Figure 5.B).

The relationship between perceptual performance and laterality score was then further examined for the two incongruent conditions and separately for each hand (Figure 6). For Δ*K* = +3, a significant positive correlation was observed for the dominant hand (Spearman with Benjamini–Hochberg correction, *ρ* = 0.75, *p* = 0.004), whereas the correlation did not reach significance for the non-dominant hand (*ρ* = 0.46, *p* = 0.074). For Δ*K* = +6, moderate but non-significant correlations were observed for both the dominant hand (*ρ* = 0.49, *p* = 0.072) and for the non-dominant hand (*ρ* = 0.54, *p* = 0.063).

**Fig. 6.**
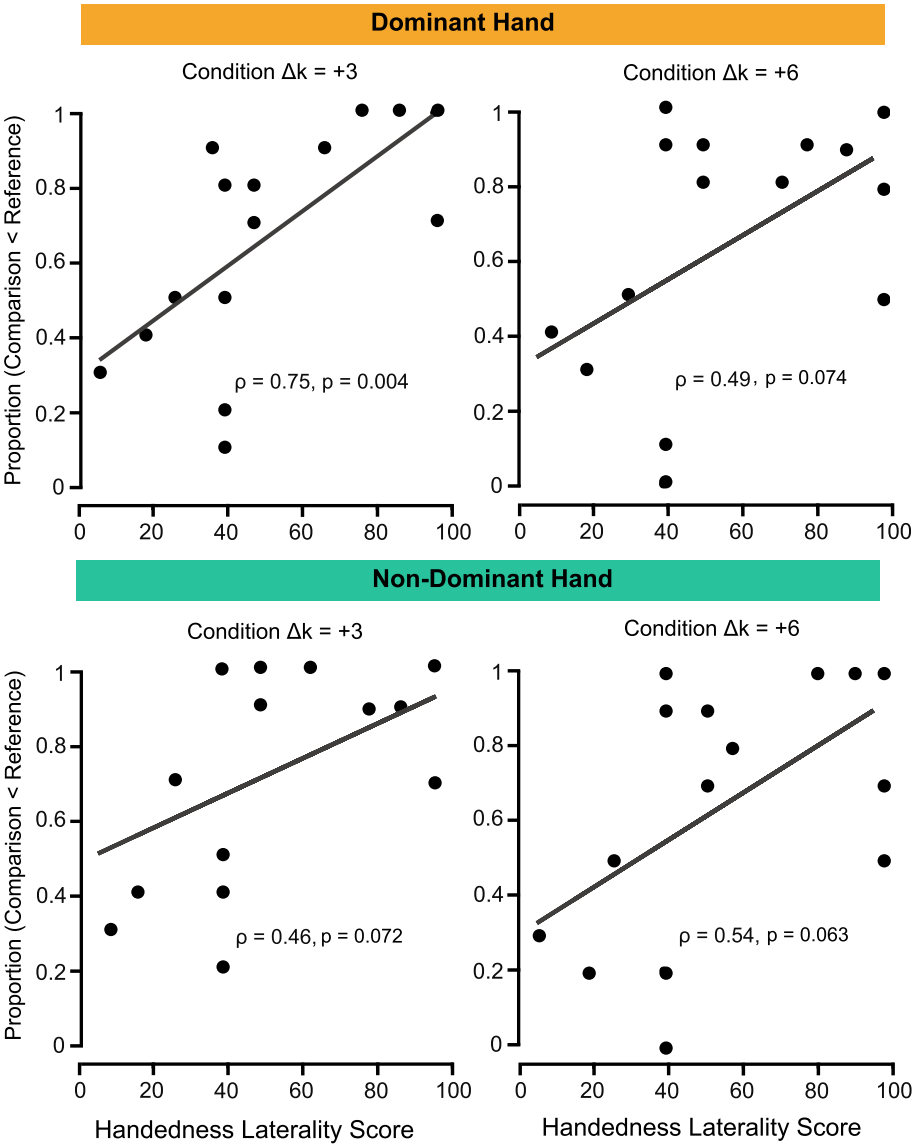
Influence of handedness laterality index score on performance. The mean proportion of trials in which the physically more compliant object was judged as more compliant is plotted as a function of the laterality score, separately for the dominant, non-dominant hands and for the two incongruent visual conditions. The data points represent values for individual participants. Spearman’s correlation coefficient (*ρ*) and associated p-values are reported.

### Force Signals Analysis

Exploratory analyses were conducted on several measures derived from the force signals to examine the influence of visual condition, interacting hand and handedness laterality index on manipulation behavior.

#### Number and duration of grasps

The total number of grasps per trial was first calculated by summing the number of grasps performed on the two objects. An overall significant effect of visual condition was found on the total number of grasps (Friedman test: *χ*^2^ = 6.53, *p* = 0.038). However, no pairwise comparisons reached significance after correction. No significant difference in the total number of grasps was found between the two hands or laterality groups (Figure 7.A).

**Fig. 7.**
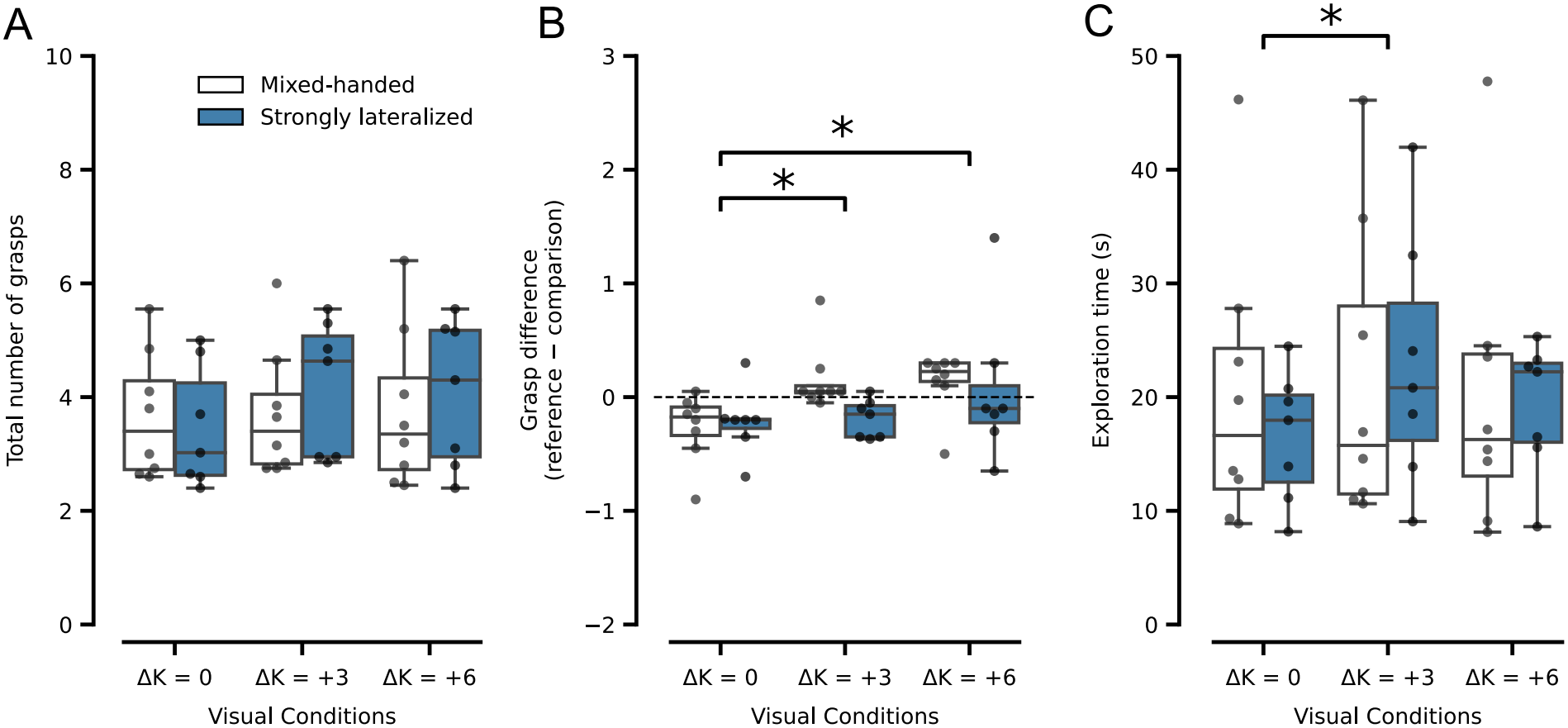
Influence of visual conditions on manipulation behavior. (A) Number of grasps as a function of the visual conditions. (B) Grasp difference as a function of the visual conditions for the two laterality groups: mixed-handed and strongly lateralized. (C) Exploration time as a function of the visual condition. Boxplots represent median, first and third quartiles. Error bars represent minimum and maximum values. Asterisks indicate significant pairwise differences between visual conditions, with data pooled across laterality groups (\**p <* 0.05, \*\**p <* 0.01, \*\*\**p <* 0.001.)

To examine how grasps were distributed between the two objects, we calculated the difference between the number of grasps performed on the reference object and the comparison object for each trial. Positive values indicated more grasps on the reference object, whereas negative values indicated more grasps on the comparison object. This difference varied significantly across visual conditions (Friedman test: *χ*^2^ = 8.17, *p* = 0.017). Post-hoc tests showed significant differences between the congruent condition and both incongruent conditions with illusions (Wilcoxon signed-rank test with Holm correction: *p* = 0.040 and *p* = 0.025, respectively), whereas no difference was found between the two incongruent conditions. No significant differences in grasp distribution were found between hands or laterality groups (Figure 7.B).

Exploration time varied significantly across visual conditions (Friedman test, *χ*^2^ = 6.53, *p* = 0.038). Post-hoc pairwise Wilcoxon signed-rank tests with Holm correction showed a significantly longer exploration time in the Δ*K* = +3 condition than in the congruent condition (*W* = 17, *p* = 0.037), while no significant differences were found for the other comparisons. Exploration time did not differ significantly between hands or laterality groups (Figure 7.C).

#### Peak Indentation Forces

Peak indentation forces, which reflect the force applied by participants when squeezing the objects, were averaged for each trial and compared across visual conditions, interacting hands, and laterality groups. No significant differences were found between any of these conditions.

## Discussion

### Visual Manipulation

This study investigated whether visual information can influence compliance perception of virtual objects. The visual deformation of the virtual object was manipulated to create mismatches between what participants were seeing and the haptic sensation they were experiencing when manipulating the objects. Our results show that visual information indeed influenced compliance judgments, with participants being more likely to judge the haptically stiffer object as more compliant when the visual deformation of the comparison object decreased. These results confirm previous findings showing that visual information can bias compliance perception (19, 26) and can be used to manipulate perceived compliance in virtual environments (20).

### Hand Dominance

We hypothesized that sensitivity to visual manipulation could differ when the object was manipulated using the dominant hand in comparison with the non-dominant hand since the provided information could be perceived as less reliable when coming from the non-dominant hand and assigned a lower sensory weight (9). However, as perceptual results did not differ significantly between the two hands, we found no evidence that the influence of visual information is dependent on the hand used to explore the objects. Previous studies have reported that the influence of incongruent visual information on haptic sensation differs with hand dominance (15, 27). For right-handed individuals, the non-dominant left hand was also associated with a stronger perception of the rubber hand illusion (17), a result interpreted from the perspective of a stronger activation of the right hemisphere rather than a lower tactile acuity or dexterity. Therefore, the magnitude and occurrence of these effects appear to depend on the task and on the property being estimated. One possible explanation could be that our task did not require a level of dexterity that distinguished the two hands, which may also explain the similar haptic exploration observed for manipulation with the dominant and non-dominant hands. In that case, the MLE would not predict a different weighting of the visual and tactile cues, as we observed in this study. Moreover, the visuo-haptic perception of compliance is also qualitatively different from the rubber hand illusion that was used in (15, 17) and affects the inner representation of the limb. Together, these results suggest that the neural pathways involved in both illusions are probably distinct.

### Handedness Score

Interestingly, although no difference was observed between dominant and non-dominant hands on compliance perception, our results show an influence of the laterality score on performance. Participants with low handedness index scores, who are considered mixed-handed, generally reported less often the comparison object as more compliant. These results are in line with previous findings showing that mixed-handed participants are more prone to the rubber hand illusion (17). However, the observed effect in that study was restricted to the non-dominant hand, while our results did not show a clear difference between the two hands. Despite this difference, the two phenomena could share some common mechanisms, since the visual illusion is superimposed on a primary haptic task and the incongruent visual information could be interpreted as an anomaly. Therefore, a greater tendency to update beliefs when anomalies are perceived could explain both results (28). However, whether this mechanism is linked to inter-hemispheric connectivity remains unclear, especially since evidence of increased connectivity in mixed-handed individuals is debated.

As this effect could be related to differences in exploratory behavior or induce them, we analyzed several metrics extracted from the force signals, including the number of grasps, exploration time and peak indentation forces. Some metrics did vary with the visual condition but none showed a consistent difference between laterality groups except for a slight tendency of mixed-handed participants to probe the reference object more often in the incongruent conditions. These results suggest that the difference in perception associated with laterality is not easily explained by clear differences in the haptic exploration of the objects. Nevertheless, force measurements were collected over a limited sensing area and may not fully capture the complexity of the haptic contact. Future experiments with soft objects that enable more spatially accurate force sensing could unravel meaningful behavioral differences between mixed-handed and strongly lateralized participants.

### Limitations

Due to the difficulty of recruiting left-handed participants with various degrees of lateralization, only right-handed participants performed the task. Further studies could examine whether a similar pattern is observed in left-handed individuals. The comparison between mixed-handed and strongly lateralized participants ultimately relies on small groups, and the results may be sensitive to the choice of cut-off value, as four participants had a laterality index score of 40. Although our visual stimuli were calibrated during a preliminary experiment, a purely visual compliance assessment would have been useful to compare the relative reliability of each cue for the reference condition in which haptic and visual cues were designed to match.

## Conclusion

Overall, this study confirms that a more rigid visual object can strongly influence the perception of tangible soft objects. The hypothesis that the interacting hand would influence the illusory effect due to a reduced reliability of the physical compliance perception was not confirmed even though the haptic task was doable but challenging. Interestingly, handedness appears to play a role in how haptic and visual information are weighted and integrated. Analysis of the grasping forces did not reveal clear differences. The greater influence of the visual cues observed in less lateralized participants may therefore reflect differences in visuo-haptic information processing rather than differences in exploratory behavior or tactile acuity. A similar phenomenon was observed for the rubber hand illusion, showing the existence of related neural mechanisms that might also play a role in our task. To elucidate the behavioral and neural mechanisms underlying this illusion, future studies will need to more precisely characterize the properties of the haptic exploration and implement new experimental conditions in combination with neuroimaging techniques, which would make it possible to identify the neural pathways that could mediate these phenomena.

## Acknowledgments

This research was funded by the European Union (ERC, TANGO, 101117300). Views and opinions expressed are however those of the authors only and do not necessarily reflect those of the European Union or the European Research Council. Neither the European Union nor the granting authority can be held responsible for them.

